# Population structure of *Phytophthora infestans* across potato-growing regions in Eastern and Southern Africa

**DOI:** 10.64898/2026.12.03.771181

**Authors:** Beka Biri, Myriam Izarra, Shadrack Nyawade, Kalpana Sharma, Chemeda Fininsa, Zelalem Bekeko, Habtamu Terefe, Abdi Mohamed, Jan Kreuze

## Abstract

Late blight, caused by *Phytophthora infestans*, is the most destructive disease of potato and remains a major constraint to potato production in eastern and southern Africa. This study investigated the genetic diversity and population structure of *P. infestans* populations from Ethiopia, Kenya, Rwanda, Uganda, Tanzania, and Malawi. A total of 350 isolates were characterized using mating type determination, mitochondrial haplotyping, and 12-plex simple sequence repeat (SSR) markers. Three major clonal lineages were identified: EU2A1, 13A2, and US1. EU2A1 predominated in Kenya, Uganda, Tanzania, and Malawi, whereas 13A2 was the dominant lineage in Ethiopia. Rwanda was the only country in which both EU2A1 and US1 were detected. Most isolates carried the Ia mitochondrial haplotype, while both A1 and A2 mating types were detected in Ethiopia. Diversity analyses identified 165 multilocus genotypes, indicating substantial genotypic variation despite the predominance of a few clonal lineages. Significant linkage disequilibrium supported a predominantly clonal population structure. These findings reveal considerable geographic variation in *P. infestans* populations across eastern and southern Africa and highlight the importance of continued regional surveillance to support resistance breeding and sustainable late blight management.

## 1. Introduction

Potato (*Solanum tuberosum* L.) plays an important role in food security and poverty alleviation across eastern and southern Africa, serving both as a nutritious staple food and as a source of income for millions of smallholder farmers. The crop is widely cultivated due to its high nutritional value, short production cycle, and adaptability to diverse agroecological conditions, which have contributed to its increasing importance in regional farming systems (Niekerk et al. 2016; Ngcaba & Maroyi 2021; Mnukwa et al. 2023). Despite its importance, potato productivity remains constrained by several biotic and abiotic factors, among which late blight is considered the most devastating disease affecting production throughout the region.

Late blight, caused by the oomycete *Phytophthora infestans,* is one of the most devastating diseases of potato worldwide and can cause severe yield losses under favorable environmental conditions (Duan et al. 2021). The pathogen continues to threaten potato production through the emergence and spread of aggressive clonal lineages capable of overcoming host resistance and challenging disease management strategies (Velasquez-Vasconez et al. 2024).

The success of *Phytophthora infestans* as a pathogen is largely attributed to its remarkable evolutionary potential, which enables rapid adaptation to changing environmental conditions, host resistance, and disease management practices (Goodwin & Drenth, 1997; Dangi et al. 2021). Although many populations are predominantly clonal, genetic variation can arise through mutation, migration, and, where compatible mating types coexist, sexual recombination (Tian et al. 2015; Tang et al. 2023). Mutation and selection can drive rapid changes in virulence and pathogenicity, even within clonally reproducing lineages (Coomber et al. 2025). Long-distance migration has also played a major role in the global dissemination of aggressive clonal lineages and mating types, reshaping population structures in many potato-growing regions (Goodwin & Drenth 1997; Martin et al. 2019). In addition, mitochondrial haplotypes and mating type distributions provide valuable tools for investigating population structure, migration pathways, and evolutionary history (Patil Vu et al. 2017; Martin et al. 2019). Consequently, continuous genetic and phenotypic characterization of *P. infestans* populations is essential for monitoring pathogen evolution and supporting effective disease management strategies (Dangi et al. 2021).

The emergence and displacement of clonal lineages are key drivers of *P. infestans* population dynamics. Newly emerging lineages are often characterized by increased aggressiveness, enhanced fitness, and reduced effectiveness of existing disease management strategies, resulting in more severe epidemics and greater challenges for potato production (Cooke et al. 2011; Wu et al. 2016). Consequently, regular monitoring of pathogen populations is essential to detect changes in lineage composition and to support the development of effective management strategies. Such monitoring commonly integrates phenotypic traits, including mating type and fungicide sensitivity, with molecular approaches that provide a more detailed understanding of population structure. Among the available molecular tools, microsatellite (SSR) markers have become widely used for characterizing genetic diversity, identifying clonal lineages, and tracking pathogen movement across regions and continents (Li et al. 2013; El-Ganainy et al. 2022).

Population studies have revealed substantial changes in the structure of *P. infestans* populations across eastern Africa during the last two decades. Historically widespread US1 lineage has largely been displaced by the invasive EU2A1 lineage, which is now the predominant clonal lineage infecting potatoes in Kenya, Uganda, Tanzania, Rwanda, and neighboring countries (Njoroge et al. 2019a, b). Although US1 persists at low frequencies in some areas, particularly in Rwanda and on tomato hosts, EU2A1 has become the dominant genotype associated with potato production throughout much of the region (Njoroge et al. 2019a). In Ethiopia, previous studies reported the predominance of the A1 mating type and the Ia mitochondrial haplotype (Shimelash et al. 2016), while subsequent SSR analyses associated the Ethiopian population with the clonal lineage EU2A1 (Mihretu et al. 2021). Similar shifts in population structure have been documented elsewhere in Africa, including the detection of the 33_A2 lineage in West Africa and the emergence of 13_A2 and 23_A1 lineages in North Africa (Nnadi et al. 2019; El-Ganainy et al. 2022). Because *P. infestans* populations are characterized by high evolutionary potential, frequent migration, and the ability to overcome host resistance and develop fungicide resistance, continuous genetic and phenotypic monitoring remains essential for effective disease management (Dangi et al. 2021).

Despite the importance of late blight to potato production in eastern Africa, comprehensive information on the genetic diversity, population structure, and evolutionary dynamics of *P. infestans* remains limited in several countries of the region. The movement of infected seed tubers and planting materials across national borders may facilitate pathogen migration and the introduction of new clonal lineages, contributing to changes in population structure and disease epidemiology (Naveed et al. 2017; Dey T et al. 2018). Such shifts can affect the effectiveness of host resistance and fungicide-based management strategies, highlighting the need for continuous surveillance of pathogen populations. Updated information on mating types, mitochondrial haplotypes, and clonal lineage composition is therefore essential to improve our understanding of pathogen population dynamics and to support breeding and late blight management programs in eastern Africa (Ghislain et al. 2019; El-Ganainy et al. 2022).

Therefore, the objective of this study was to characterize the population structure of *P. infestans* collected from eastern and southern Africa.

## 2. Materials and methods

### 2.1. Sample collection and sampling methods of potato late blight

During 2024–2025, potato leaflets exhibiting typical symptoms of late blight were collected from six major potato-growing countries in the Eastern and Southern Africa region: Ethiopia, Kenya, Rwanda, Uganda, Malawi, and Tanzania. A total of 350 infected leaf samples were collected, comprising 69 from Ethiopia, 102 from Kenya, 75 from Rwanda, 53 from Uganda, 1 from Malawi, and 50 from Tanzania (Table 1).

The number of isolates collected from each geographic location and the corresponding altitude ranges are presented in Table 1. Detailed isolate metadata, including geographic origin and sampling information, are provided in Table 1 and Table S1.

**Table 1.**
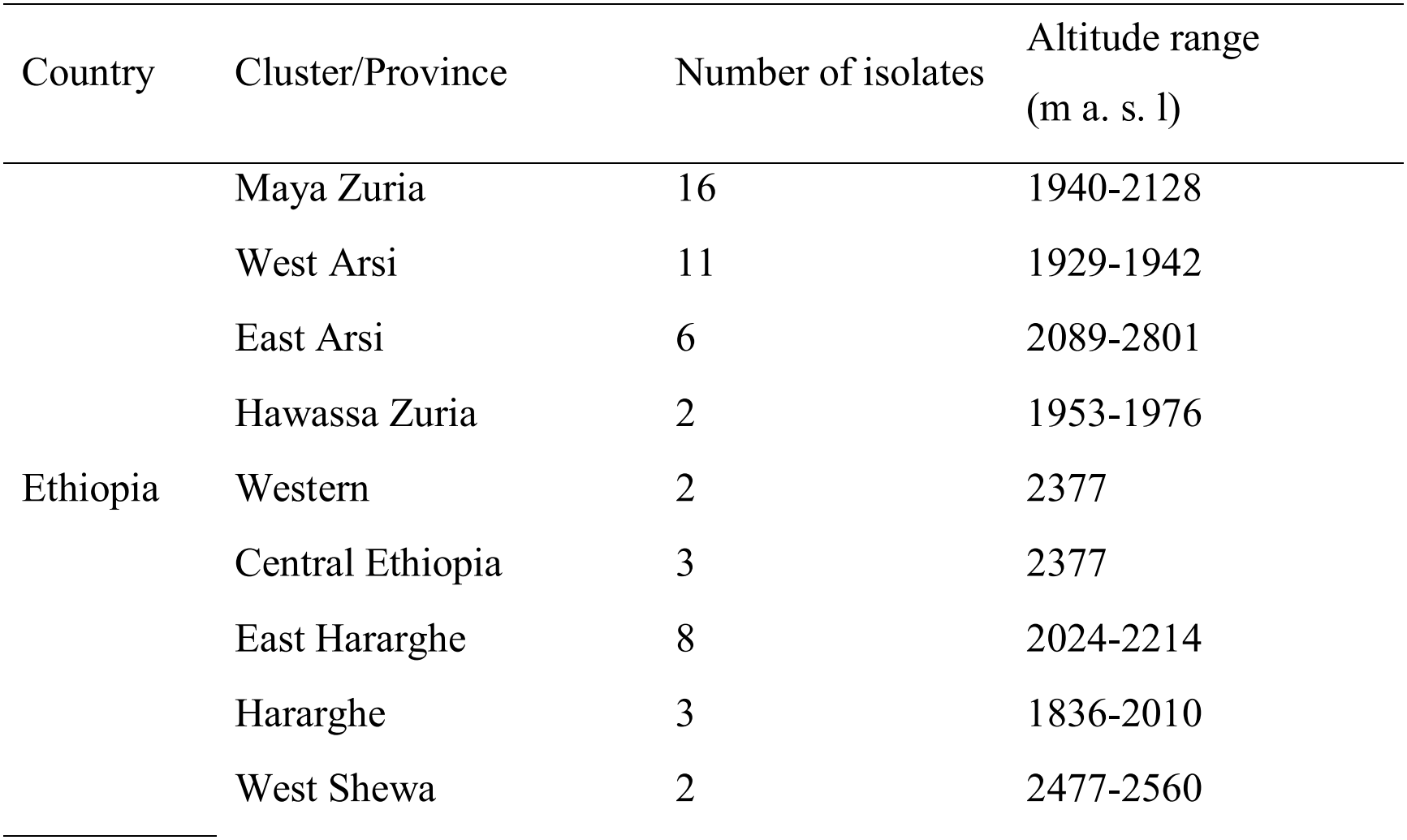
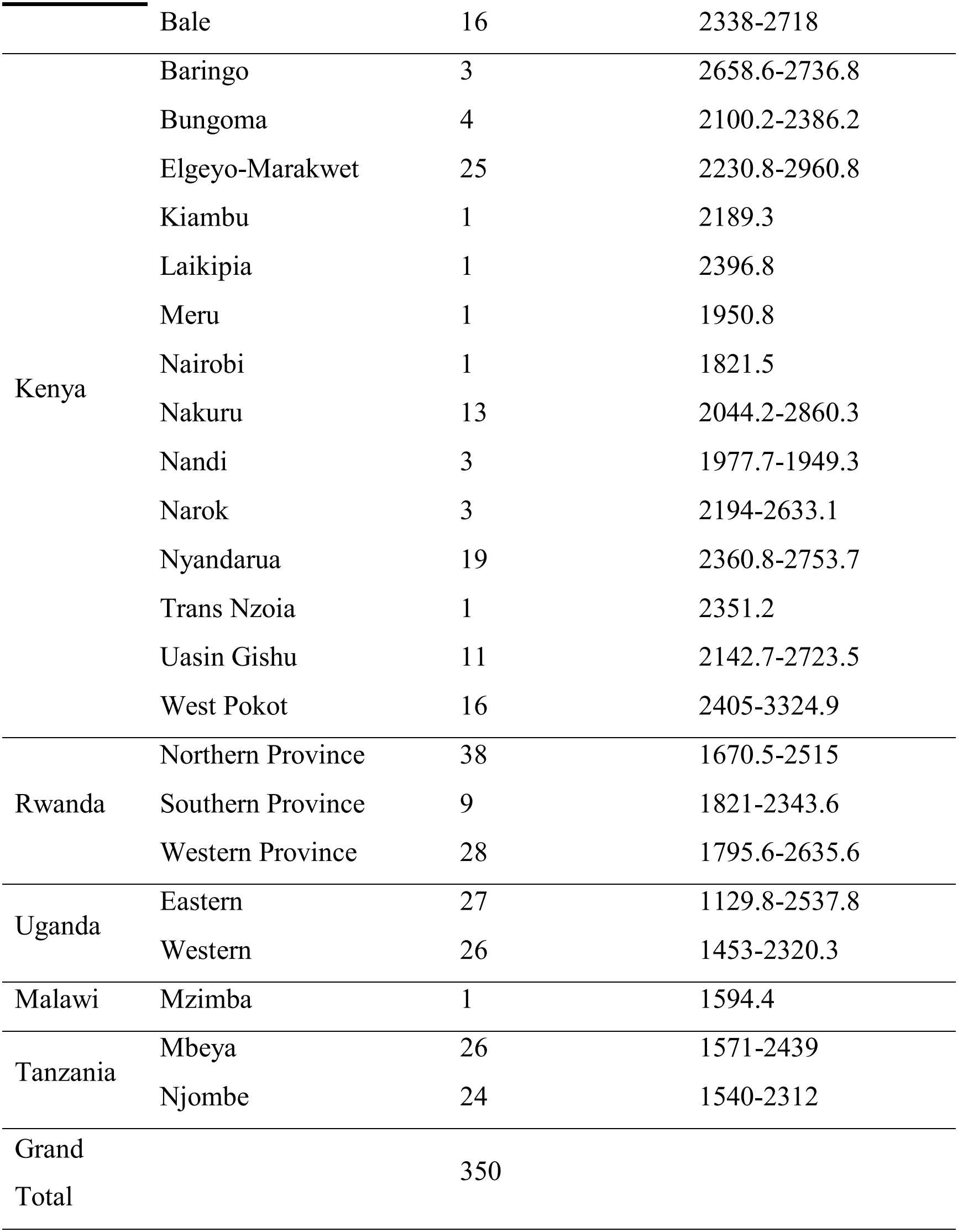
Number and altitude range of *Phytophthora infestans* samples collected in Eastern and Southern Africa.

To capture the geographic diversity of *P. infestans* populations, sampling took place across various potato-producing districts, counties, provinces, or clusters within each country.

Samples were collected using Whatman FTA cards (catalog n° WB120055; GE Healthcare UK Ltd.) according to the manufacturer’s instructions (Cooke 2020). Sporulating lesions were passed individually onto the FTA cards in the field, with the sporulating surface facing downward to capture pathogen material (Gamboa et al. 2019). FTA cards were stored in zip-lock bags and shipped to the Pathology Laboratory at the International Potato Center (CIP), Lima, Peru, for further analysis.

### 2.2. Genotypic Analysis

Genomic DNA was extracted from FTA cards (Qiagen^®^) following the manufacturer’s instructions with minor modifications. Two 3-mm punches were excised from each card and washed twice with modified TE^-1^ buffer (10 mM Tris and 0.1 mM EDTA). The punches were subsequently suspended in 50 µL of TE buffer (10 mM Tris and 1 mM EDTA) and incubated at 95 °C for 5 min and stored at −20 °C until further use.

### 2.3. Mating type

Mating type was determined by PCR-RFLP using W16-1 and W16-2 following Judelson et al. (1995) with primers W16-1 (5’-AAC ACG CAC AGG CAT ATA AAT GTA-3’) and W16-2 (5’-GCG TAA TGT AGC GTA ACA GCT CTC-3’). PCR amplifications were performed in 20 µL reactions containing 4 µL of 5× Gotaq buffer (Promega), 6 µL MgCl (25 mM), 0.2 µL dNTP mix (100 µM), 0.4 µL of each primer, 1 U Gotaq DNA polymerase (Promega), and 10 ng of genomic DNA. Cycling conditions consisted of an initial denaturation at 95 °C for 5 min, followed by 30 cycles of denaturation at 95 °C for 1 min, primer annealing at 53 °C for 1 min, and 72 °C for 1 min, with a final extension at 72 °C for 10 min. PCR products were digested with HaeIII at 37°C for 3 h as described by Brylińska et al. (2018).

### 2.4. Mitochondrial haplotype

Mitochondrial haplotypes were determined by PCR-RFLP according to Griffith & Shaw (1998). Target mitochondrial regions were amplified using the P2 primer pair, followed by digestion of PCR products with *MspI.* Restriction profiles were separated by electrophoresis and compared with reference isolates corresponding to Ia, Ib, IIa, and Ic for haplotype assignment.

### 2.5. Molecular Markers

All isolates were genotyped using a 12-plex microsatellite (SSR) panel following the protocols described by Li et al. (2013) and subsequently modified by Saville et al. (2016). PCR amplifications were carried out using the Type-it Microsatellite PCR Kit (Qiagen^®^) according to the procedure of Saville et al. (2016).

Amplified fragments were submitted to Arizona State University for fragment analysis. For each sample, 2 µL of a 1:50 dilution of the PCR product was mixed with formamide containing the LIZ500 internal size standard and analyzed on an ABI 3730 DNA Analyzer. Allele sizes were scored using GeneMarker v1.9 (SoftGenetics) following the allele-binning criteria described by Li et al. (2013).

Clonal lineages were assigned by comparing multilocus SSR profiles with reference genotypes representing previously characterized lineages, including EU_2A1, green33, 23A1_33, 13A2_101, and US1 (the James Hutton Institute). Also, ET1 was used as the Ethiopian control (Mihretu et al. 2021).

### 2.6. Data Analysis

All statistical analyses were performed in R version 4.3.1 (R Core Team 2018). Locus and population-level genetic parameters, including the number of multilocus genotypes (MLGs), were calculated using the package poppr (Kamvar et al. 2014).

Reference isolates representing known clonal lineages were excluded from analyses of genetic diversity, such as MLG counts, diversity indices, and linkage disequilibrium, to avoid inflating estimates of genotypic richness. However, these reference isolates were retained in clustering and relationship analyses, including principal coordinate’s analysis (PCoA), minimum spanning networks (MSN), and phylogenetic reconstruction, to facilitate lineage identification and validation.

To minimize the influence of repeated sampling of identical genotypes, datasets were clone-corrected when appropriate by retaining a single representative of each multilocus genotype. The degree of clonality was evaluated using the index of association (IA) and the standardized index of association (r̄D), with statistical significance assessed through 999 permutations. Population structure was explored using principal coordinates analysis (PCoA), based on Bruvo’s genetic distance (Bruvo et al. 2004), as implemented in the package *polysat* (Clark & Jasieniuk 2011). Genetic relationships among genotypes were further examined through a minimum spanning network (MSN) generated in poppr (Kamvar et al. 2014) and by constructing a Neighbor-joining phylogenetic tree using Bruvo’s distance and the BioNJ algorithm (Saitou & Nei 1987; Gascuel O. 1997).

Genetic diversity was assessed for each lineage using Simpson’s and Shannon–Wiener diversity indices. Genotypic richness was estimated as the expected number of multilocus genotypes (eMLG), standardized to the smallest population sample size using rarefaction (Simpson 1949; Shannon 2001).

Partitioning of genetic variation within and among populations was evaluated through analysis of molecular variance (AMOVA), and statistical significance was determined using 999 permutations.

## 3. Results

### 3.1. *Phytophthora infestans* isolates analyzed

A total of 350 *Phytophthora infestans* isolates were analyzed in this study. In Ethiopia, 69 infected potato leaf samples were collected from Maya Zuria (n=16), West Arsi (n=11), East Arsi (n=6), Hawassa Zuria (n=2), Western Ethiopia (n=2), Central Ethiopia (n=3), East Hararghe (n=8), Hararghe (n=3), West Shewa (n=2), and Bale (n=16). In Kenya, 102 infected potato leaves were from the cluster of Baringo (n=3), Bungoma (n=4), Elgeyo-Marakwet (n=25), Kiambu (n=1), Laikipia (n=1), Meru (n=1), Nairobi (n=1), Nakuru (n=13), Nandi (n=3), Narok (n=3), Nyandarua (n=19), Trans Nzoia (n=1), Uasin Gishu (n=11), and West Pokot (n=16). In Rwanda, 75 are from the provinces of Northern (n=38), Southern (n=9), and Western (n=28). In Uganda, 53 are from the provinces of Eastern (n=27) and Western (n=26). In Malawi, 1 from the cluster of Mzimba; and in Tanzania, 50 from the clusters of Mbeya (n=26) and Njombe (n=24) (Table 1). Detailed metadata are provided in Tables 1 and S1.

### 3.2. Mating type test

The PCR-RFLP assay using primers W16-1 and W16-2 produced the expected amplification profile, A1 isolates retained the undigested 557-bp fragment, whereas A2 isolates were characterized by the diagnostic 457-bp fragment following the *HaeIII* digestion.

Mating type was successfully determined for 345 of the 350 *P. infestans* samples analyzed. Both A1 and A2 mating types were detected among Ethiopian isolates, whereas only the A1 mating type was identified in other African countries surveyed. In Ethiopia, 58 of the 69 isolates (84.1%) were classified as A2 and 11 (15.9%) as A1. In contrast, all isolates from Kenya (n=102), Rwanda (n=70), Uganda (n=53), Tanzania (n=50), and Malawi (n=1) were classified as A1 (Table S1, Figure S1).

### 3.3. Mitochondrial haplotype

Mitochondrial haplotypes were determined by PCR-RFLP analysis of the P2 mitochondrial region followed by the digestion with *MspI.* A total of 350 isolates collected from 6 African countries were analyzed. The mitochondrial haplotype Ia was the most prevalent, accounting for 338 isolates (96.6%). All isolates from Ethiopia (n=69), Kenya (n=102), Uganda (n=53), Malawi (n=1), and Tanzania (n=50) were assigned to haplotype Ia. In Rwanda, most isolates belonged to haplotype Ia (n=63), whereas 12 were identified as haplotype Ib (Table S1, Figure S2).

### 3.4. Population structure

Principal coordinates analysis (PCoA) based on Bruvo’s genetic distance revealed three major genetic clusters defined by the reference genotypes included in the analysis (Figure 1). The first cluster was associated with the reference genotype 13A2 and contained the majority of Ethiopian isolates. The second and largest cluster grouped around the EU2A1 reference genotype and included most isolates from Kenya, Uganda, Tanzania, Malawi, and a proportion of the Rwandan isolates. A third cluster was associated with the US1 reference genotype and comprised a small subset of isolates from Rwanda

**Figure 1.**
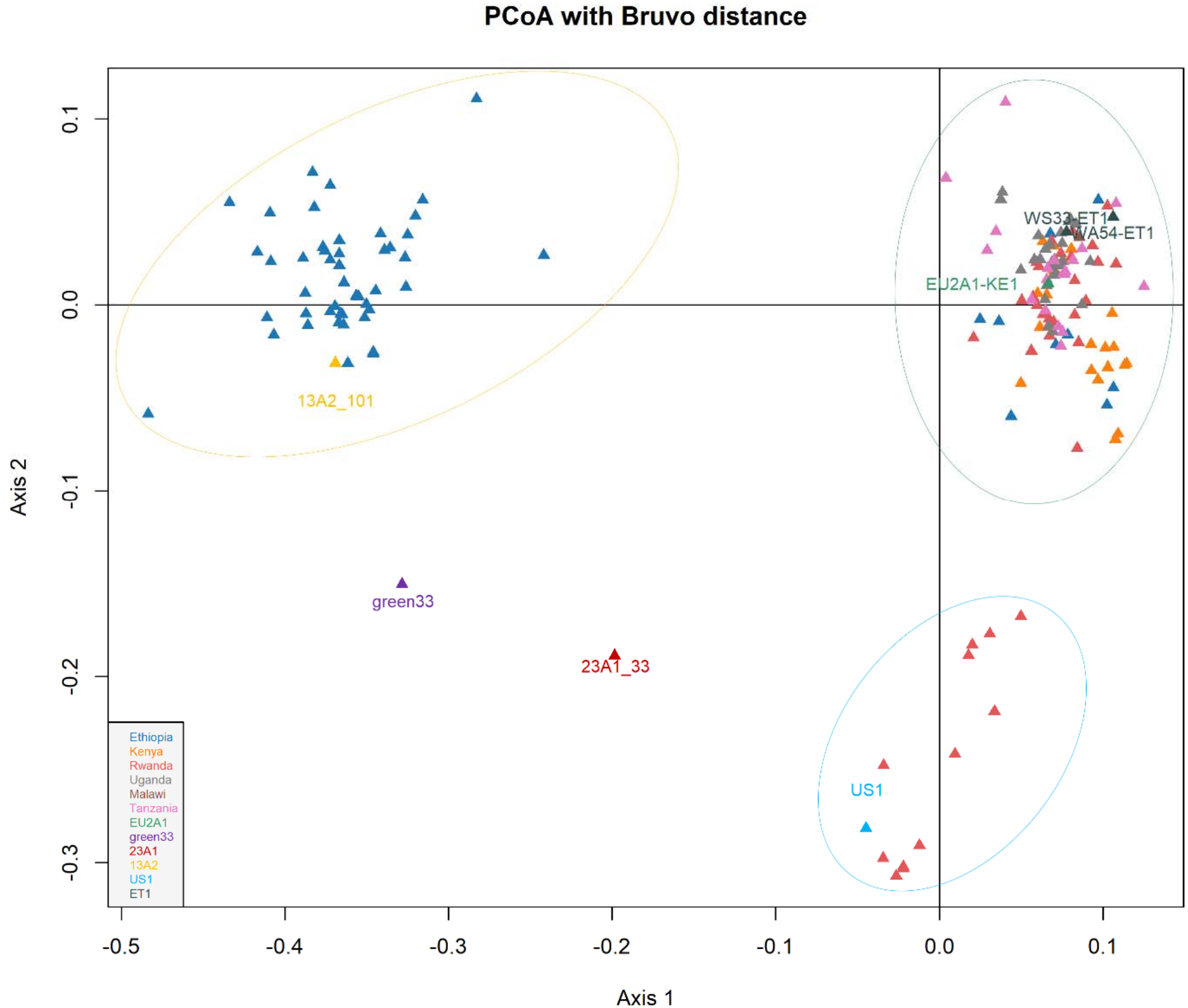
Principal coordinate analysis (PCoA) based on Bruvo’s genetic distance calculated from SSR marker data for *Phytophthora infestans* isolates. References were used as clonal lineages: 13A2, 23A1, US1, green33, 23A1, and ET1.

### 3.5. Clonal Lineage Distribution

SSR genotyping and phylogenetic analysis identified three clonal lineages among the *P. infestans* isolates analyzed: EU2A1, 13A2, and US1 (Figure 2). The lineage EU2A1 was the most prevalent, accounting for 280 of the 350 isolates (80%), and was detected in all six countries included in this study. All isolates from Kenya (n=102), Uganda (n=53), Tanzania (n=50), and Malawi (n=1) belonged to the EU2A1 lineage. In Rwanda, EU2A1 represented 63 of the 75 isolates analyzed (84%).

**Figure 2.**
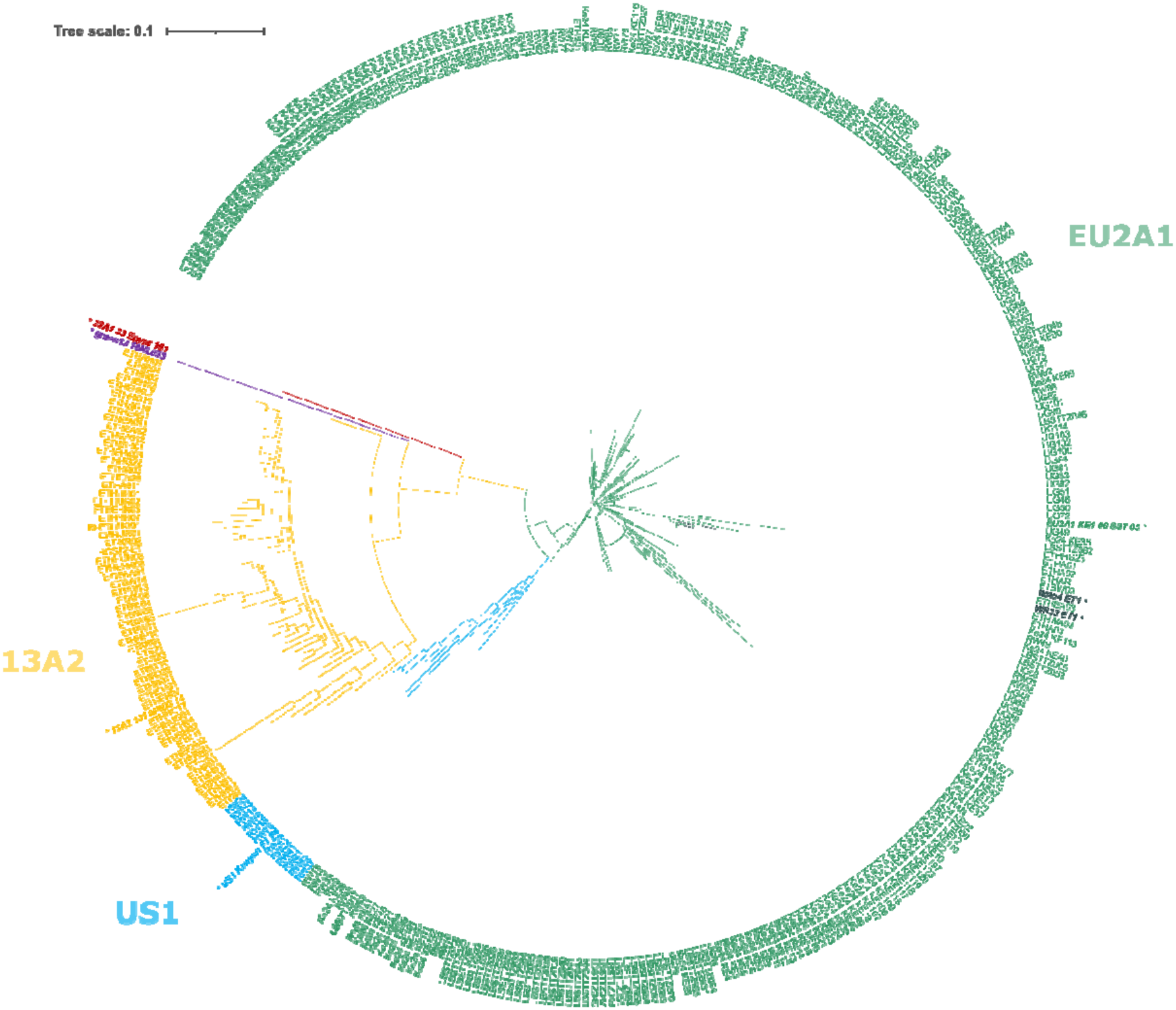
Neighbor-joining tree based on Bruvo’s genetic distance showing relationships among *Phytophthora infestans* isolates and reference clonal lineages. (*) References were used as clonal lineages: 13A2, 23A1, US1, green33, 23A1, and ET1.

The lineage 13A2 was detected exclusively in Ethiopia, where it comprised 58 of the 69 isolates (84.1%). In contrast, the US1 lineage was identified only in Rwanda and represented 12 of the 75 isolates collected there (16%).

Mapping of clonal lineage distribution highlighted marked geographic differences among countries (Figure 3). EU2A1 was the most widespread lineage and was detected throughout eastern Africa. In contrast, 13A2 was found exclusively in Ethiopia, whereas US1 was restricted to Rwanda.

**Figure 3.**
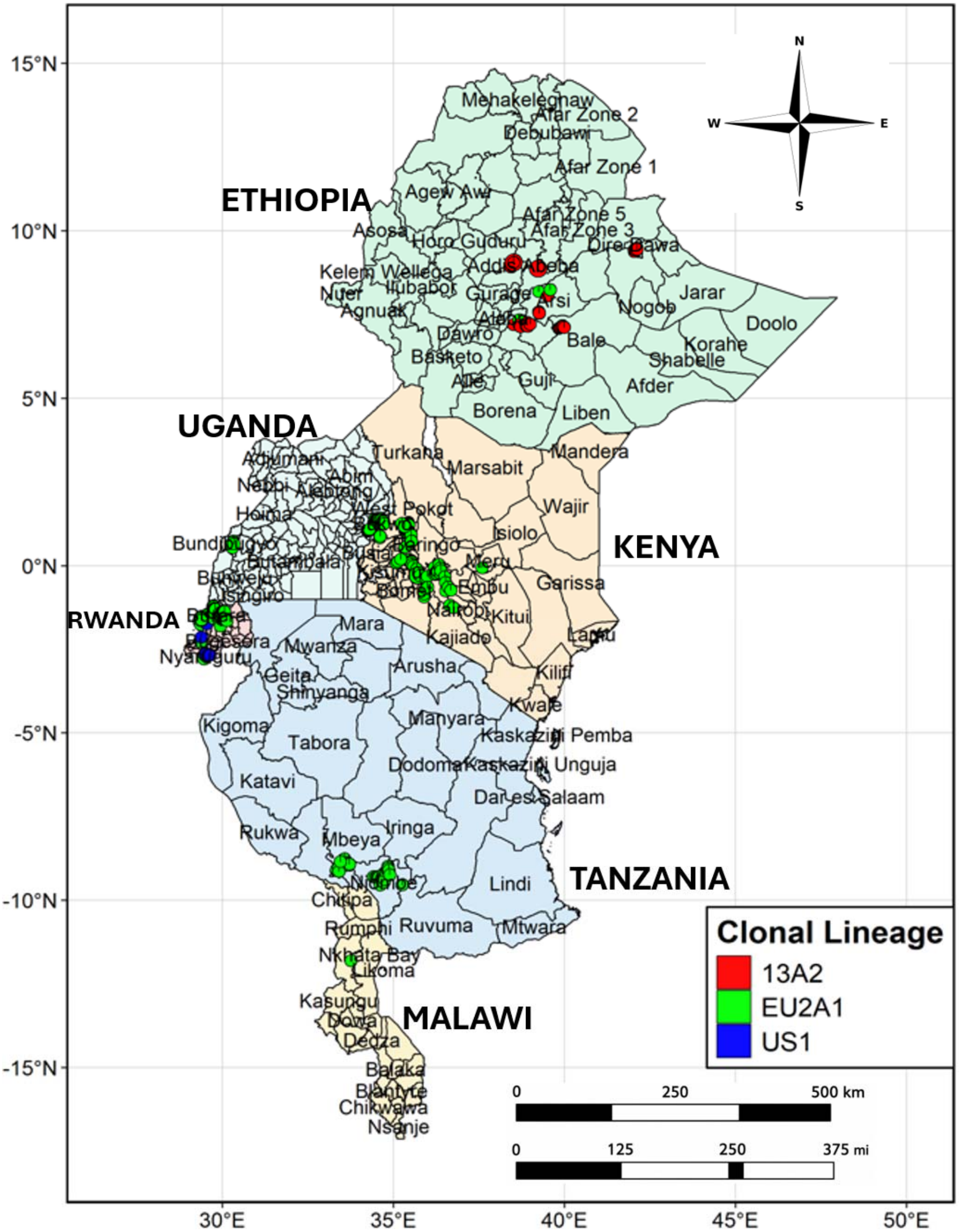
Geographical distribution of *Phytophthora infestans* clonal lineages across Eastern and Southern Africa

### 3.6. Multilocus Genotypic

The minimum spanning network (MSN) identified 172 multilocus genotypes among the isolates analyzed, including the references (Figure 4). The network revealed two major clusters corresponding to the dominant clonal lineages EU2A1 and 13A2, whereas US1 formed a smaller, distinct cluster. The most common genotypes were MLG135 (n=52), MLG156 (n=40), and MLG155 (n=29).

**Figure 4.**
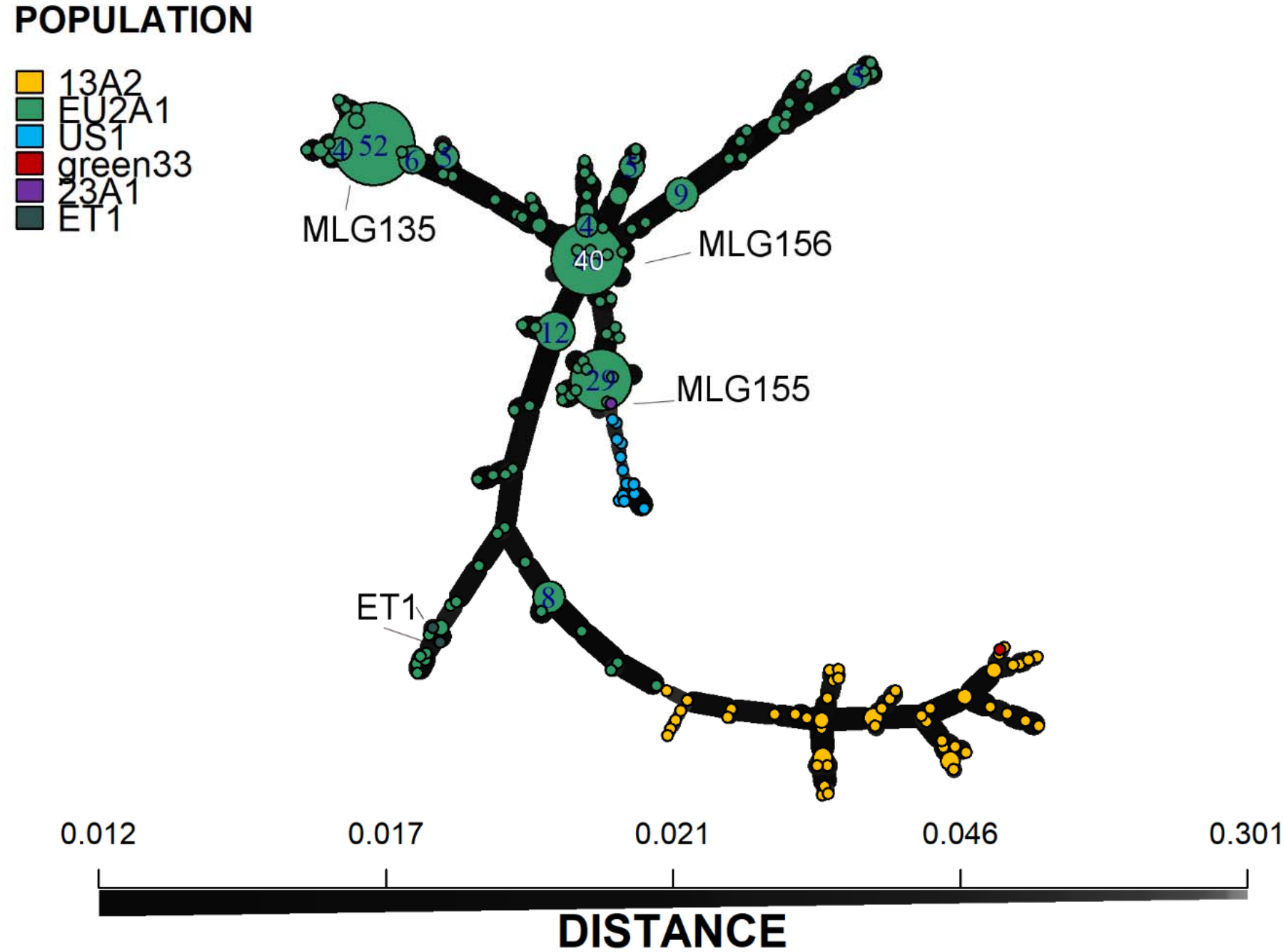
Minimum spanning network of *Phytophthora infestans* multilocus genotypes (MLGs) based on Bruvo’s genetic distance. References were used as clonal lineages: 13A2, 23A1, US1, green33, 23A1, and ET1.

A total of 165 multilocus genotypes (MLGs) were identified among 350 *P. infestans* isolates analyzed. Ethiopia exhibited the highest genotypic diversity, with 59 MLGs and the highest values of eMLG (9.76), Shannon diversity (H=4.01), and genotypic diversity (G=50.12) (Table 2). Rwanda also displayed relatively high diversity (46 MLGs; H=3.33), whereas Kenya, despite having the largest sample size, showed lower genotypic diversity (26 MLGs; H=2.18), suggesting the predominance of a limited number of successful clonal genotypes.

**Table 2.** Diversity statistics for microsatellite data across 12 loci in *Phytophthora* infestans populations from Ethiopia, Kenya, Rwanda, Uganda, Malawi, and Tanzania.

| **Pop** | **N** | **MLG** | **eMLG** | **SE** | **H** | **G** | **lambda** | **E.5** | **Hexp, and** | **Ia** | **rbarD** |
|---|---|---|---|---|---|---|---|---|---|---|---|
| Ethiopia | 69 | 59 | 9.76 | 0.479 | 4.01 | 50.12 | 0.98 | 0.907 | 0.507 | 4.09 | 0.4128 |
| Kenya | 102 | 26 | 5.44 | 1.272 | 2.18 | 5.07 | 0.803 | 0.519 | 0.464 | 0.818 | 0.1234 |
| Rwanda | 75 | 46 | 8.16 | 1.236 | 3.33 | 12.47 | 0.92 | 0.425 | 0.525 | 2.848 | 0.3407 |
| Uganda | 53 | 27 | 7.66 | 1.218 | 2.85 | 11.02 | 0.909 | 0.615 | 0.464 | 0.217 | 0.0334 |
| Malawi | 1 | 1 | 1 | 0 | 0 | 1 | 0 | NaN | 0.667 | NA | NA |
| Tanzania | 50 | 19 | 5.17 | 1.354 | 1.91 | 3.05 | 0.672 | 0.357 | 0.434 | 1.559 | 0.1917 |
| Total | 350 | 165 | 8.49 | 1.152 | 4.17 | 21.14 | 0.953 | 0.316 | 0.536 | 4.512 | 0.4617 |

*N* number of individuals, *MLG* number of multilocus genotypes, *eMLG* expected number of MLGs, *SE* standard error. The subsequent columns are descriptors of MLG diversity: *H* Shannon-*Weiner Index*, *H Stoddart and Taylor’s Index (G), lambda* Simpson’s index, *E.5* Evenness, *H<sub>exp</sub>* Nei’s unbiased gene diversity. *IA* Index of Association, *rbarD* standardized index of association.

Overall diversity indices were high (H = 4.17; λ = 0.953), reflecting the presence of numerous multilocus genotypes across the population. Nevertheless, the low evenness value (E.5 = 0.316) suggests that a few dominant genotypes were much more common than the majority of the genotypes detected.

Significant multilocus linkage disequilibrium was detected (IA = 4.512, P = 0.001; rbarD = 0.462, P = 0.001), indicating non-random associations among loci and supporting a predominantly clonal population structure. This pattern was consistent with the widespread occurrence of the EU2A1 lineage across eastern Africa and the repeated detection of common multilocus genotypes. Although both A1 and A2 mating types were detected in Ethiopia, the strong linkage disequilibrium suggests that clonal reproduction remains the primary driver of population structure in the region.

The 12 SSR loci were polymorphic and showed moderate to high levels of diversity (mean 1-D = 0.53; Hexp = 0.54; Evenness = 0.77). SSR4 was the most informative marker, exhibiting the highest gene diversity (Hexp = 0.81) and, together with G11, the highest allelic richness (12 alleles). In contrast, SSR2 showed the lowest level of polymorphism (Hexp = 0.16). Overall, the SSR marker set provided sufficient discriminatory power to differentiate multilocus genotypes and characterize population structure across the study region (Table 3).

**Table 3.** Population statistics for the 12 microsatellite loci in *Phytophthora* populations from Ethiopia, Kenya, Rwanda, Uganda, Malawi, and Tanzania.

| **locus** | **allele** | **1-D** | **Hexp** | **Evenness** |
|---|---|---|---|---|
| D13 | 11 | 0.44 | 0.44 | 0.4 |
| SSR8 | 6 | 0.67 | 0.67 | 0.94 |
| SSR4 | 12 | 0.81 | 0.81 | 0.78 |
| Pi04 | 3 | 0.52 | 0.52 | 0.92 |
| Pi70 | 3 | 0.5 | 0.5 | 0.89 |
| SSR6 | 3 | 0.56 | 0.57 | 0.88 |
| Pi63 | 3 | 0.66 | 0.66 | 0.99 |
| G11 | 12 | 0.65 | 0.65 | 0.71 |
| SSR3 | 7 | 0.6 | 0.6 | 0.79 |
| SSR11 | 4 | 0.51 | 0.51 | 0.88 |
| SSR2 | 3 | 0.16 | 0.16 | 0.47 |
| Pi4B | 4 | 0.32 | 0.32 | 0.55 |
| mean | 5.92 | 0.53 | 0.54 | 0.77 |

According to the analysis of molecular variance (AMOVA), the majority of genetic variation, specifically 62.3%, was due to differences among clonal lineages, as shown in Table 4. Within-sample variation contributed 30.3% to the total variance, while differences among samples within the same clonal lineages accounted for just 7.5%. There was significant genetic differentiation both within samples and among samples within clonal lineages, with a P-value of 0.001. These findings suggest that clonal lineage is the main factor influencing the genetic structure of the regional *P. infestans* population.

**Table 4.** Analysis of molecular variance (AMOVA) of *Phytophthora isolates* from Ethiopia, Kenya, Rwanda, Uganda, Malawi, and Tanzania.

|  |  |  |  | Components of covariance |  | Monte-Carlo test for significance repeat=999 |  |  |  |
|  | Df | Sum Sq | Mean Sq | Sigma | % | Obs | Std.Obs | Alter | Pvalue |
|---|---|---|---|---|---|---|---|---|---|
| Within samples | 170 | 80.728 | 0.475 | 0.475 | 30.263 | 0.475 | -53.106 | less | 0.001 |
| Between samples within lineage | 5 | 13.056 | 2.611 | 0.117 | 7.467 | 0.117 | 16.517 | greater | 0.001 |
| Between lineage | 2 | 92.269 | 46.134 | 0.977 | 62.270 | 0.977 | 2.089 | greater | 0.08 |
| Total | 177 | 186.052 | 1.051 | 1.569 | 100.000 |  |  |  |  |

## 4. Discussion

The population structure of *Phytophthora infestans* in eastern and southern Africa was dominated by a few clonal lineages, although notable differences were observed across countries. The E2A1 lineage predominated in Kenya, Uganda, Tanzania, and Malawi, whereas Ethiopia was largely dominated by the 13A2 lineage. Rwanda was the only country in which both EU2A1 and US1 lineages were detected. This distribution suggests that, despite regional connectivity, there is significant geographic variation in the composition of lineages across eastern Africa.

The predominance of the EU2A1 lineage in Kenya, Uganda, Tanzania, and Malawi is consistent with previous studies documenting the widespread establishment of this lineage across eastern Africa following the displacement of the historical US1 lineage (Njoroge et al. 2019b, a). Population survey conducted across eastern African regions showed that EU2A1 became the dominant lineage infecting potato crops, whereas US1 persisted only at low frequencies in a few areas. The successful establishment of EU2A1 has been attributed to its competitive fitness advantage and possibly greater aggressiveness under local environmental conditions (Njoroge et al. 2019a). The occurrence of EU2A1 in Malawi is consistent with the regional pattern; however, only a single isolate from Malawi was successfully genotyped in the present study. Therefore, additional sampling will be required to determine whether the lineage composition observed here is representative of the broader *P. infestans* in the country.

The population structure observed in Ethiopia differed from previous reports. Using 12-plex SSR markers, Mihretu et al. (2021) described Ethiopian populations as being dominated by the EU2A1 lineage and identified a distinct genotype designated ET-1. In addition, all isolates examined in that study carried the Ia mitochondrial haplotype, and the historical US1 was not detected. In contrast, the present study identified 13A2 as the predominant lineage in Ethiopia, while EU2A1 was detected at a lower frequency. The predominance of 13A2 is noteworthy because this lineage has been associated with high aggressiveness, rapid spread, and severe late blight epidemics in several potato-growing regions worldwide (Cooke et al. 2012; El-Ganainy et al. 2022). To facilitate comparison with previous studies, representative ET-1 reference isolates were included in the clustering analyses. These isolates grouped within the EU2A1 cluster, suggesting that the distinction previously observed may have reflected the more limited data set available at the time rather than a separate clonal lineage.

Mating type and mitochondrial haplotype analyses provided additional insights into the evolutionary dynamics of *P. infestans* populations in the region. Previous studies in Ethiopia reported populations dominated by the A1 mating type and the Ia mitochondrial haplotype (Shimelash et al. 2016), while all isolates characterized by Mihretu et al. (2021) also carried the Ia haplotype. In the present study, Ia remained the predominant mitochondrial haplotype across the sampled populations, supporting previous evidence of its widespread distribution in eastern Africa. However, both A1 and A2 mating types were detected among Ethiopian isolates, indicating a more complex population structure than previously reported. The presence of both mating types may increase the potential for genetic diversification where compatible isolates coexist, although the significant linkage disequilibrium detected in this study suggests that clonal reproduction remains the predominant mode of propagation. Although some US1 isolates from Rwanda showed unexpected mating type profiles, their lineage assignment was consistently supported by both SSR genotyping and mitochondrial haplotype data. This discrepancy may therefore reflect the reported limitations of the W16 marker for certain US1 genotypes rather than incorrect lineage assignment (Brylińska et al. 2018).

Despite the predominance of a few clonal lineages, the regional *P. infestans* population showed considerable multilocus genotypic diversity. The high Shannon diversity (H=4.17) and Simpson’s diversity index (λ=0.953), together with the detection of numerous multilocus genotypes, indicate that substantial genetic variation exists within the sampled population. However, the low evenness value (E.5=0.316) suggests that this diversity was not evenly distributed, with a small number of MLGs accounting for a large proportion of isolates. Similar patterns have been reported in the other *P. infestans* populations, where mutation accumulation within successful clonal lineages generates substantial genotypic variation despite limited sexual reproduction (Goodwin et al. 1994; Martin et al. 2019). Significant multilocus linkage disequilibrium (IA=4.512, P=0.001; rbarD=0.462, P=0.001) further supports a predominantly clonal population structure (Kamvar et al. 2014). Together, these findings suggest that much of the observed MLG diversity reflects mutation-driven diversification within established clonal lineages rather than frequent sexual recombination.

The population structure inferred from the PCoA, phylogenetic reconstruction, and minimum spanning network was highly consistent, with all approaches identifying three principal genetic groups corresponding to the clonal lineages EU2A1, 13A2, and US1. The concordance among these independent analytical methods supports the robustness of lineage assignment and highlights the importance of clonal lineages as the primary units structuring *P. infestans* populations in eastern and southern Africa. This pattern was further supported by the AMOVA, which revealed that most of the genetic variation was attributable to differences among lineages rather than within them. The strong genetic differentiation among lineages, together with the significant linkage disequilibrium observed in the population, reinforces the view that clonal expansion remains the dominant force shaping regional population structure. Similar patterns have been reported in other *P. infestans* populations worldwide, where a limited number of successful clonal lineages account for most of the observed genetic structure despite the presence of numerous multilocus genotypes (Naveed et al. 2017; Martin et al. 2019).

The distribution of clonal lineages observed in this study has important implications for late blight management in eastern and southern Africa. The widespread occurrence of EU2A1 and the predominance of 13A2 in Ethiopia suggest that the movement of infected seed tubers may play an important role in shaping regional *P. infestans* populations (Njoroge et al. 2019a; Van der Waals et al. 2020). These findings highlight the need for continued population monitoring to detect shifts in lineage composition and support breeding programs aimed at developing durable resistance. Improved surveillance and access to pathogen-free planting material will be essential for sustainable late blight management across the region.

## Author contributions

B. Biri: Resources, data curation, investigation, writing—review & editing.

M. Izarra: Methodology, investigation, formal analysis, data curation, visualization, writing – original draft, writing – review & editing.

S. Nyawade: Resources, data curation, visualization, writing – review & editing.

K. Sharma: Writing – review & editing. Ch. Fininsa: Writing – review & editing. H.Terefe: Writing – review & editing.

Z. Bekeko: Writing – review & editing.

A. Mohamed: Writing – review & editing.

J. Kreuze: Supervision, Writing – review & editing.

## Acknowledgements

The authors are grateful to the International Livestock Research Institute (ILRI) for administrative support during the Ethiopia sampling work. We thank Freddy Ventura for technical support during sample processing at CIP-Lima and Edson Saadan (Tanzania) and Akech Winnifred (Uganda) for coordination and sample collection. We also acknowledge the Rwanda Agriculture and Animal Resources Development Board (RAB); the County Governments of Nakuru and Nyandarua (Kenya); the District Local Governments in Uganda; the District Agricultural and Livestock Farmers’ Organizations (DALFOs) in Tanzania; Haramaya University (Ethiopia); and the Bvumbwe and Chitedze Agricultural Research Stations (Malawi) for their support with sample and field data collection.

## Supplementary Information

### Supplementary Table Legend

**Table S1.** All data of the *Phytophthora infestans* isolates characterized in this study

### Supplementary Figures

**Figure S1.**
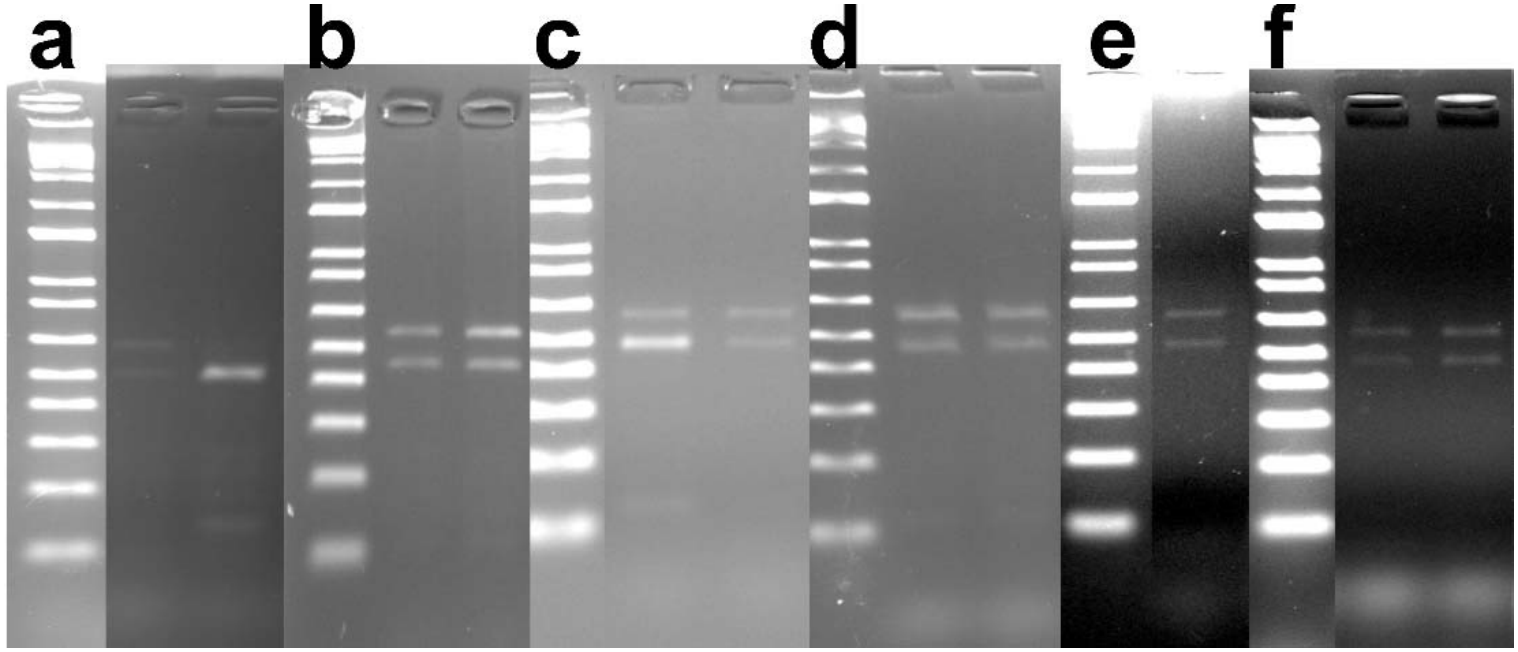
HaeIII Restriction Enzyme Digestion of PCR using W16 Primer Set in selected isolates from a. Ethiopia (ETHAR, ETHHG19), b. Kenya (Ke24-KE24, Ke24_KE25), c. Rwanda (RW21, RW39), d. Uganda (UG46, UG47), e. Malawi (MW42), f. Tanzania (LBSTTZ021, LBSTTZ023). Ladder 1Kb plus

**Figure S2.**
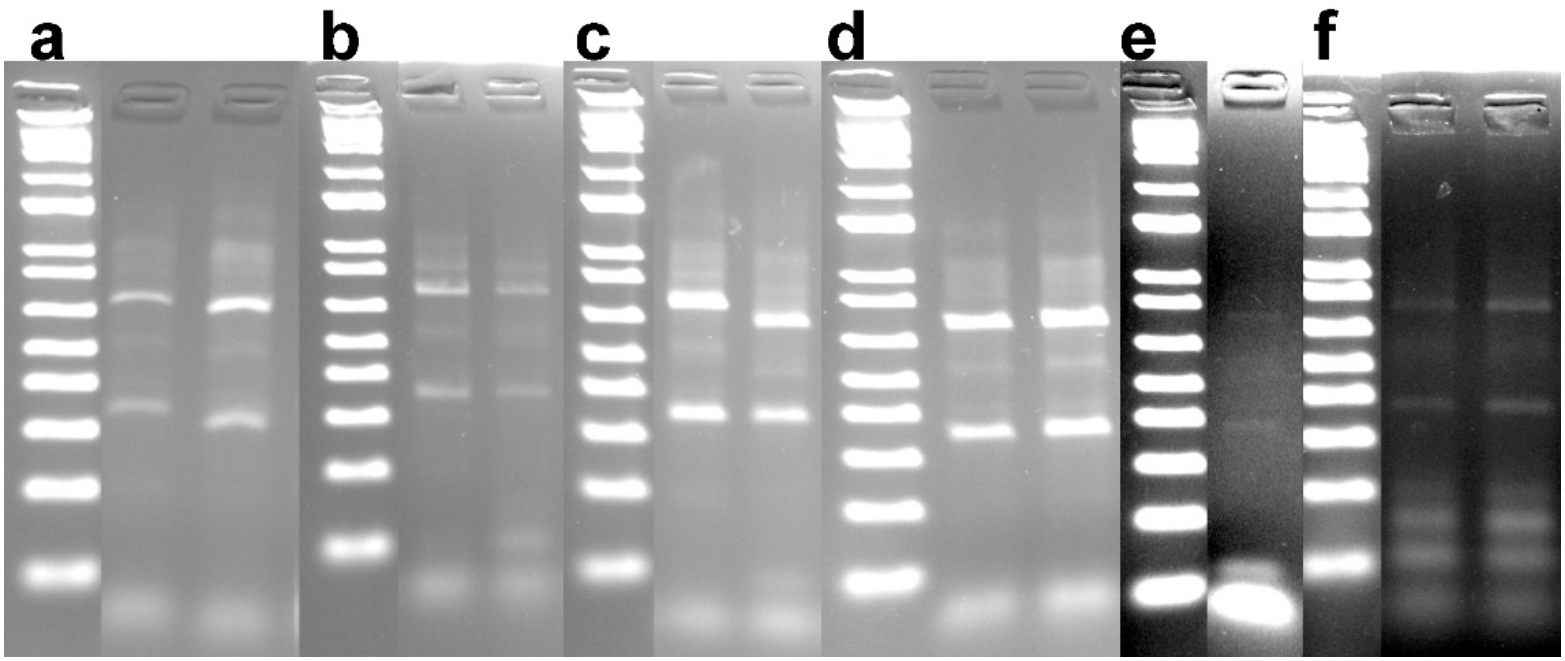
Results of Restriction fragments from digestion of the P2 region with enzyme *MspI* fr from selected isolates.

