## Supplementary material for "Population structure of *Phytophthora infestans* across potato-growing regions in Eastern and Southern Africa": Figure S1, Figure S2

**Supplementary Information**

Supplementary Table Legend

**Table S1**. All data of the *Phytophthora infestans* isolates characterized in this study

Supplementary Figures

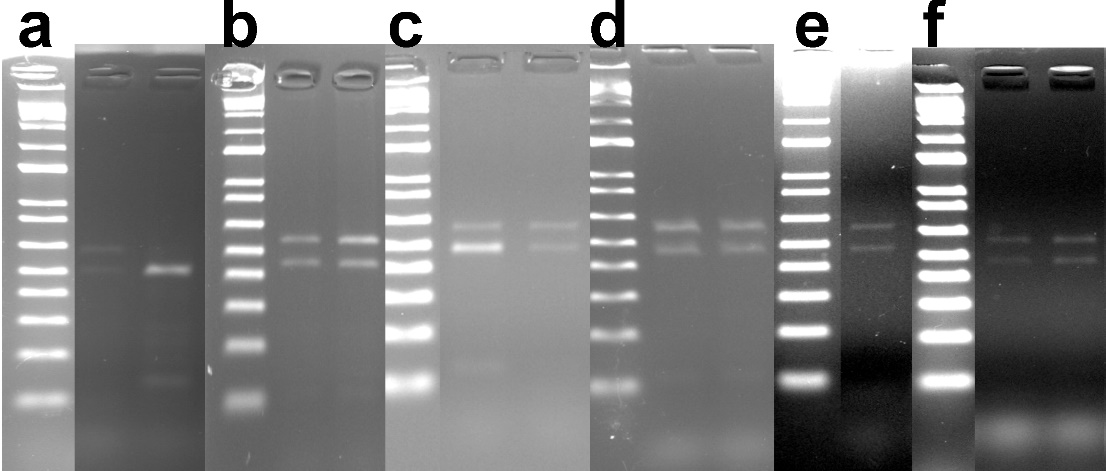

**Figure S1**. HaeIII Restriction Enzyme Digestion of PCR using W16 Primer Set in selected isolates from a. Ethiopia (ETHAR, ETHHG19), b. Kenya (Ke24-KE24, Ke24_KE25), c. Rwanda (RW21, RW39), d. Uganda (UG46, UG47), e. Malawi (MW42), f. Tanzania (LBSTTZ021, LBSTTZ023). Ladder 1Kb plus

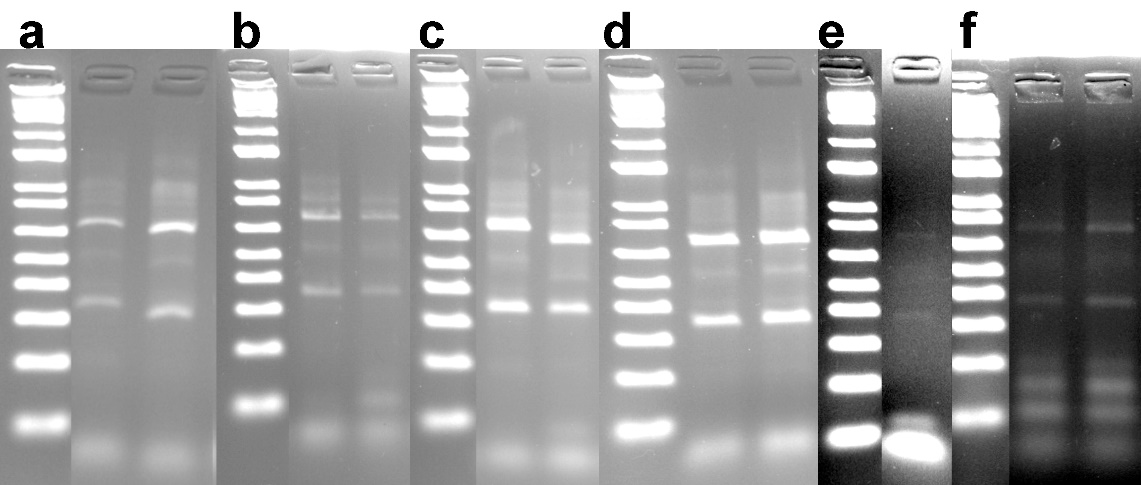

**Figure S2**. Results of Restriction fragments from digestion of the P2 region with enzyme *MspI* with selected isolates from a. Ethiopia (ETHAR, ETHHG19), b. Kenya (Ke24-KE2, Ke24_KE3), c. Rwanda (Rw82, Rw76), d. Uganda (UG46, UG47), e. Malawi (MW42), f. Tanzania (LBSTTZ021, LBSTTZ023). Ladder 1Kb plus
